# Experimental Phasing by Dynamical Electron Diffraction

**DOI:** 10.64898/2026.12.21.775898

**Authors:** Denver R. Hopkins, Timothy Low-Beer, Purna Chandra Rao Vasireddy, Katherine A. Spoth, Michael W. Martynowycz

## Abstract

Electrons can reach the same diffraction spot by different paths through a crystal. An electron can scatter once on its way to the spot or scatter several times. The waves arriving along these paths interfere. As a result, two measurements of the same reflection under different diffraction conditions can give quite different intensities. Here we show that we can recover crystallographic phases in three dimensions from these differences. We either tilted the beam between rotation sweeps of one crystal or collected a single sweep from each of several crystals. Starting from random phases, we obtained potential maps of thiostrepton, tyrosine, histidine, treosulfan and the protein crambin. We used no starting model, direct methods or density modification. For the small molecules, we recovered the hand directly from the maps without adding heavy atoms or changing the wavelength. At 5 Å we recovered the shape of thiostrepton from just 62 reflections. Dynamical scattering allows us to phase molecular crystals well below the atomic resolution usually required for direct methods.

## Main

To calculate a map of a crystal, we sum Fourier waves. Each wave has an amplitude and a phase. In the kinematic approximation the intensity of a diffraction spot is proportional to the square of the amplitude. We do not measure the phases. Without them, we cannot calculate a map. This is the phase problem. In small-molecule crystallography we commonly solve the phase problem by direct methods, which exploit statistical relationships among structure factors that arise when the density is concentrated at individual atoms.^1–4^ Direct methods often fail when the data fall short of atomic resolution, roughly 1.2 Å, or the Sheldrick limit.^5^ In X-ray crystallography we can obtain experimental phases by changing the wavelength or adding heavy atoms to the crystal.^6,7^ If we have a similar or predicted structure, we can use it for molecular replacement.^8^ In some cases, even radiation damage can give us phases, both in X-ray and in electron crystallography.^9,10^ In electron diffraction we have no routine equivalent of anomalous phasing. If molecular replacement and direct methods fail, we are mostly out of luck.

Electrons interact with matter orders of magnitude more strongly than X-rays. This has enabled structures to be determined from crystals too small for conventional X-ray or neutron diffraction experiments.^11–13^ It also means that an electron can scatter more than once on its way through a crystal. This multiple elastic, or dynamical, scattering redistributes the intensities we use to estimate the amplitudes. Reflections that should agree often do not. We spend a good deal of time trying to minimize these differences when we collect and process electron diffraction data. Once we have solved the structure, we can account for dynamical scattering during refinement. Doing so improves the visibility of hydrogen atoms,^14^ determines the absolute structures of chiral molecules^15^ and reduces residuals.^16,17^

Yet for decades we have known that dynamical scattering carries phase information.^18–20^ Electrons arriving at a given Bragg spot through different scattering paths interfere. The interference depends on the same combinations of phases, or triplet invariants, that Hauptman and Karle used in direct methods.^1^ Here the phase relationship enters the measured intensity through the scattering itself. We do not have to resolve individual atoms for two beams to interfere. There is no reason for the interference to disappear at the Sheldrick limit. Dynamical interference has been used to measure individual phase invariants.^21,22^ Convergent-beam and rocked-beam experiments have been used to recover projected structures of inorganic crystals^23,24^ and to study anthracene.^25^ Donatelli and Spence demonstrated phase recovery from simulated many-beam intensities in combination with charge flipping.^26^ Could we do this in three dimensions with ordinary continuous rotation data from beam-sensitive molecular crystals?

Here we show that the individual measurements we ordinarily merge contain enough information to phase molecular crystals in three dimensions. We first estimate how much of the intensity of each spot we can explain without knowing the phases. We then use the differences that remain to find the phases. In effect, each crystal becomes an interferometer. We tried this on the cyclic peptide thiostrepton, two amino acids, the chemotherapy drug treosulfan and the protein crambin. In each case we calculated the map first. We then overlaid an atomic model to see how well we had done.

## Results

### Crystallographic phases from dynamical interference

We measured the same reflection, (4 3 9), five times on a single crystal of thiostrepton. Between nominal beam tilts of +10 and +20 mrad the integrated intensity increased 2.5-fold (**Fig. 1a,c,d**). Only part of that change carries phase information. Even if only the transmitted beam and one diffracted beam are excited, intensity can pass from one to the other and back again. The phases acquired in scattering out and back cancel. The intensity depends on the amplitude of the structure factor, the thickness of the crystal and the diffraction geometry. We can correct for this two-beam extinction without knowing the phase.

**Figure 1.**
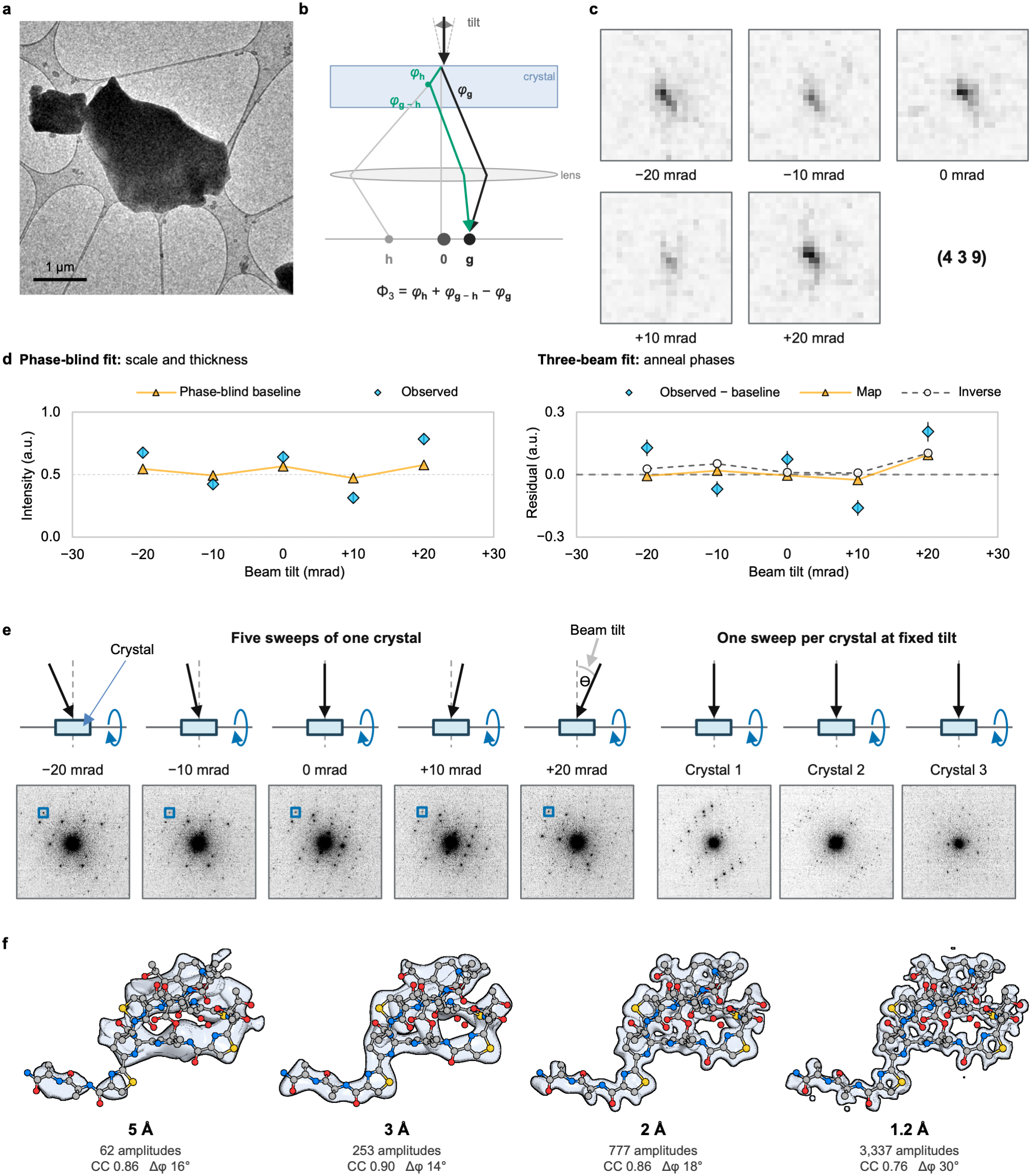
Phasing the cyclic peptide thiostrepton by dynamical diffraction. **a**, Crystal used for the five sweeps. **b**, Electrons reach g directly or through h. Beam tilt changes the relative contributions of the two paths. **c**, Eight-frame sums of (4 3 9) at five nominal beam tilts on the same intensity scale. **d**, Observed intensities and fitted baseline (left). Residuals and calculated interference for the map and its inverse (right). Error bars give the integration uncertainty. **e**, Five sweeps of one crystal and one sweep each of three crystals. Boxes mark (4 3 9). **f**, Maps phased separately at each cutoff and contoured at 1σ within 1.6 Å of the overlaid model. CC and Δφ give the unmasked map correlation and amplitude-weighted mean phase error against 9CQ0.

A third beam turns the crystal into an interferometer. An electron can scatter directly into beam **g** or first into **h** and then into **g**, with a second scattering vector **g** − **h** (**Fig. 1b**). The crystallographic phase difference between these paths is the triplet invariant

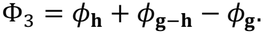

In classical direct methods, atomicity tends to favor a triplet phase near zero for strong reflections.^27^ In a very thin crystal the extra scattering event introduces a quarter-cycle shift. The leading interference term varies as sinΦ_3_ and changes sign on inversion. We can therefore determine which hand of the map agrees with the intensities before we have built a single atom into it.

Several paths contribute to the intensity of one spot. How do we sort them out? We can change how much each path contributes without changing the phases we are trying to determine. We either tilted the beam between sweeps of one crystal or left the beam alone and collected one sweep from each of several differently oriented crystals (Fig. 1e). In the second experiment the crystals can differ in thickness and orientation. We assume they have the same structure and therefore the same phases.

We first estimated how bright each spot should be without knowing the phases. For the small molecules and thiostrepton we used many-beam Bloch-wave calculations with random phase sets and their inverses. For crambin we used a much faster two-beam approximation. We fitted scales and thickness distributions for each sweep and asked how much brighter or dimmer each spot was than expected. Starting from random phases, we used simulated annealing to find one set of phases whose calculated interference best explained these differences across all sweeps. We selected the solution by its diffraction score (Methods and Supplementary Table 1). For (4 3 9), the calculated interference accounts for about a third of the residual increase between +10 and +20 mrad (Fig. 1d).

### Ab initio phasing of thiostrepton down to 5 Å

We attempted five rotation sweeps on each of seven thiostrepton crystals. One sweep failed during collection. After integration, we set aside all five sweeps of one crystal for validation, leaving 29 sweeps from six crystals for phasing. At 1.2 Å we obtained 643,221 observations of 3,337 unique reflections. The resulting map had a correlation coefficient (CC) of 0.762 with the map calculated from the deposited structure (PDB 9CQ0)^28^ and a mean phase error of 29.8°. Weighting the amplitudes by our confidence in each phase increased the CC to 0.837.

As a control, we determined whether it mattered which way the beam was tilted when a spot got brighter. Take the five measurements of (4 3 9) in Fig. 1c,d. At +10 mrad the spot was dimmer than expected. At +20 mrad it was brighter. We kept the expected brightness at each tilt but shuffled which tilt went with which increase or decrease. We did this separately for each reflection and phased the data again. The map CC fell from 0.762 to 0.012. We used this shuffle control for all five structures.

How much of the data could we throw away and still get a map? We went back to the integrated intensities and cut the data before estimating either amplitudes or phases. We started from scratch at 2, 3 and 5 Å (Fig. 1f). At 5 Å there were just 62 unique reflections. These were enough to recover the shape of thiostrepton (CC 0.859, mean phase error 15.9°). At 6 Å, with 39 reflections, we could no longer recover the map.

### Phasing from fewer sweeps and single crystals

At 2 Å a single continuous rotation dataset from one crystal of thiostrepton failed to phase (CC 0.182, phase error 79.9°). Taking three passes at different beam tilts from that same crystal gave a map with a CC of 0.784 and a phase error of 28.0°. Including all five tilts improved these to 0.809 and 24.4°. More interestingly, leaving the beam untilted and taking just one sweep from each of the six crystals also resulted in a correct map at 2 Å (CC 0.762, phase error 30.5°).

Would two groups of different crystals give us the same map? We divided the six crystals into two groups of three and phased them independently. Reflections up to 3 Å and coarser were used to put the two maps on the same origin. For the 524 remaining reflections between 3 and 2 Å, the maps agreed at CC 0.658, compared with −0.009 after shuffling. When we repeated the experiment with data to 1.2 Å, agreement between the maps fell to the level of the shuffled controls at about 1.4 Å.

### Beam tilts and single sweeps of small molecules

We next tried both approaches on L-tyrosine (Fig. 2a). At 0.70 Å we obtained very similar maps using five tilts on each of five crystals or single sweeps from 13 crystals (CC 0.826 and 0.822, respectively). We could still phase tyrosine at 1.6 Å with the tilted data and at 1.4 Å with the single sweeps (Fig. 2b,c). Five passes over one crystal, each at a different beam tilt, also gave us a map at 1.0 Å (Fig. 2d). We similarly phased L-histidine hydrochloride monohydrate at 0.61 and 1.2 Å using 37 sweeps from 17 crystals (Fig. 2e,f).

**Figure 2.**
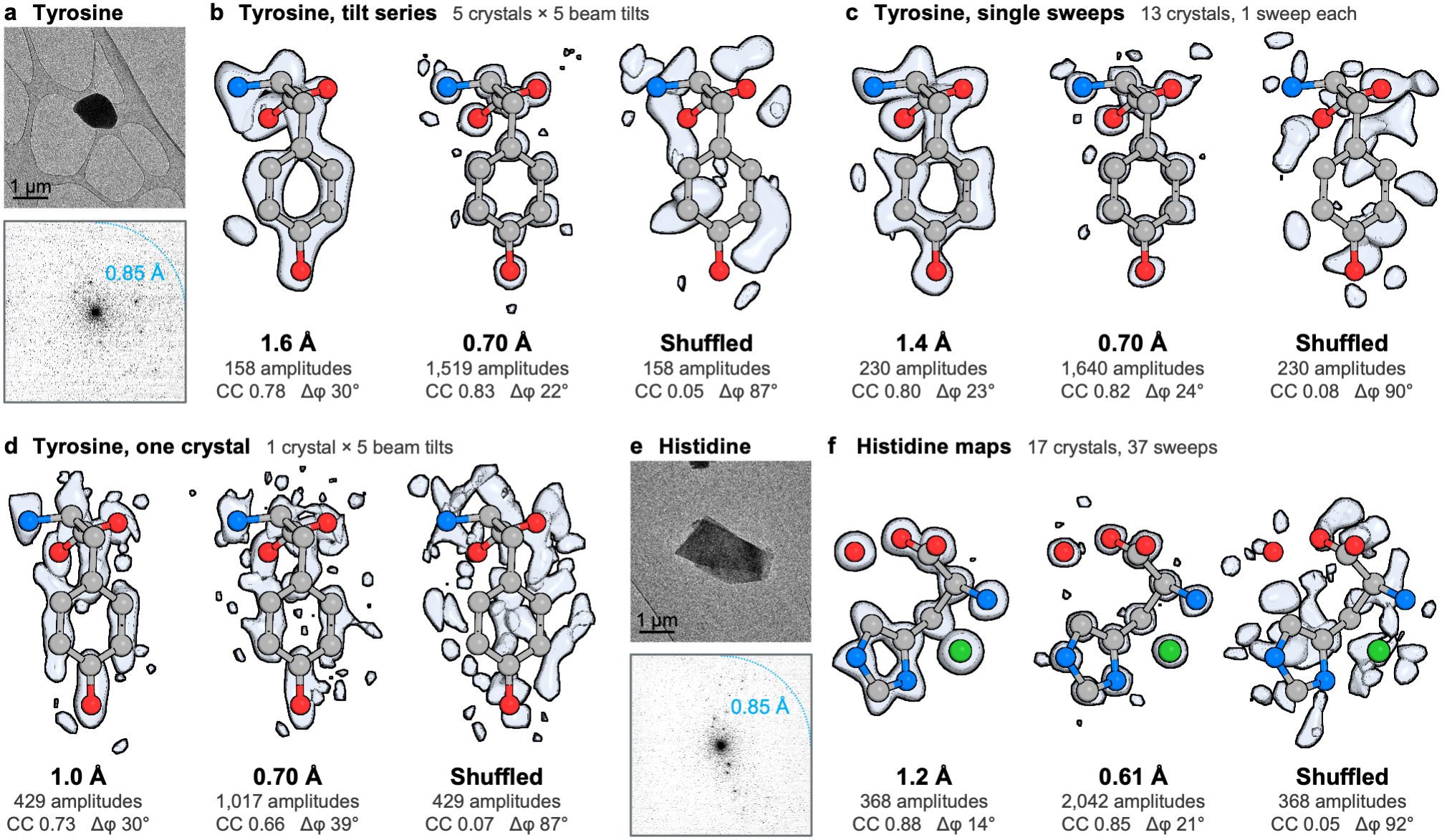
Dynamical phasing of two small molecules. **a**, L-Tyrosine crystal (scale bar, 1 µm) and diffraction summed over 1° of rotation (ring, 0.85 Å). **b–d**, Tyrosine maps from five tilts on each of five crystals (**b**), single sweeps from 13 crystals (**c**) and five tilts on one crystal (**d). e**, L-Histidine hydrochloride monohydrate crystal and diffraction, as in **a. f**, Histidine maps. Shuffled maps use the coarser cutoff in each set. Maps are contoured at 1.5σ within 1.6 Å of the model. CC and Δφ give the map correlation and amplitude-weighted mean phase error against the refined structure.

### Experimental crystal structure of the drug treosulfan

For the structures above we could always go back and compare our maps with known structures. We could find no published atomic coordinates for the chemotherapy drug treosulfan, though two patents report unit cells and space groups for two crystal forms.^29,30^ We dissolved treosulfan in ethyl acetate and let the solution evaporate slowly in a vial. We put a transmission electron microscopy grid in the vial and shook it. Microcrystals were abundant on the grid (Fig. 3a,b). The crystals were quite radiation sensitive. Even so, we collected 82 usable sweeps from 20 crystals and obtained phases for 2,424 reflections to 0.60 Å in space group P2_1_ (a = 5.61 Å, b = 9.15 Å, c = 11.52 Å, β = 95.7°), consistent with form B.

**Figure 3.**
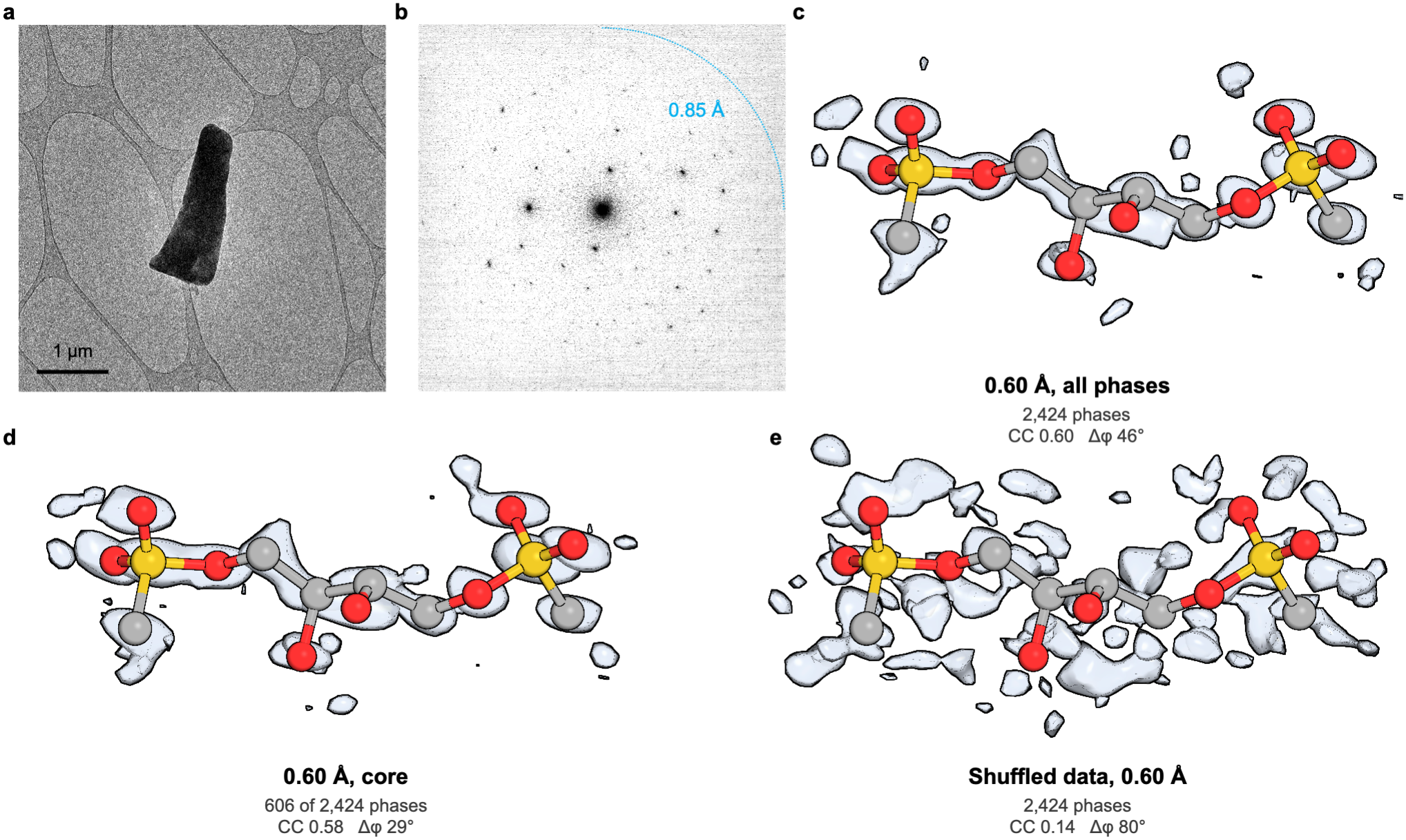
Phasing the drug treosulfan. **a**, Treosulfan crystal. **b**, Diffraction from the same crystal summed over 1° of rotation (ring, 0.85 Å, detector corners, 0.59 Å). **c**, All 2,424 phases with confidence-weighted amplitudes. **d**, The 606 reflections with the strongest calculated dynamical coupling, using phases from the same search. **e**, As in **c** after shuffling. Maps are contoured at 1.5σ within 1.6 Å of the model. CC uses all 2,424 indices, with zeros outside the core in **d**. Δφ is the amplitude-weighted mean phase error over the terms shown.

For the phase search the reflections are initially sorted by how strongly they coupled to one another. What would the map look like if we kept just the first quarter of that list? We calculated maps with all 2,424 phases and with just the first 606 from the same search (Fig. 3c,d).

We separately solved the structure with SHELXT^4^ and refined it with GROND.^31^ The 16 strongest peaks in the 606-term map were within 0.30 Å of all 16 nonhydrogen atoms (median 0.10 Å). Using all 2,424 reflections, we located 15 atoms before weighting the amplitudes and all 16 after weighting (Fig. 3c). The weighted shuffle gave two peaks near real atoms at best (Fig. 3e). The hand was already apparent in the experimental map and agreed with the dynamical refinement (Supplementary Tables 3 and 4).

### Ab initio dynamical phasing of the protein crambin

We thought we would need the tilts. Yet single sweeps had worked on both tyrosine and thiostrepton. Could we do this with a protein? We had already collected the data. We originally solved the 46-residue protein crambin by merging single rotation sweeps from 58 crystals to 0.85 Å and placing an ideal five-residue helix followed by density modification (PDB 9PIS).^32,33^ We went back to the integrated data from XDS. This time we cut the data to 2 Å, split the crystals into two groups of 29 and started both searches from random phases. We used no atoms, fragments, molecular replacement, direct methods or density modification. We did not supply a solvent fraction.

In each group we selected 1,024 reflections by their calculated dynamical coupling. Each gives one Fourier coefficient for the map, with an amplitude and a phase. The two groups had 905 reflections in common. On these reflections the maps agreed at CC 0.853. Inverting one map dropped the CC to 0.114. We then used only the 388 reflections at 3 Å and coarser to put the maps on the same origin. For the remaining 517 reflections between 3 and 2 Å, the CC was 0.822. After shuffling it was −0.014 (Fig. 4c).

**Figure 4.**
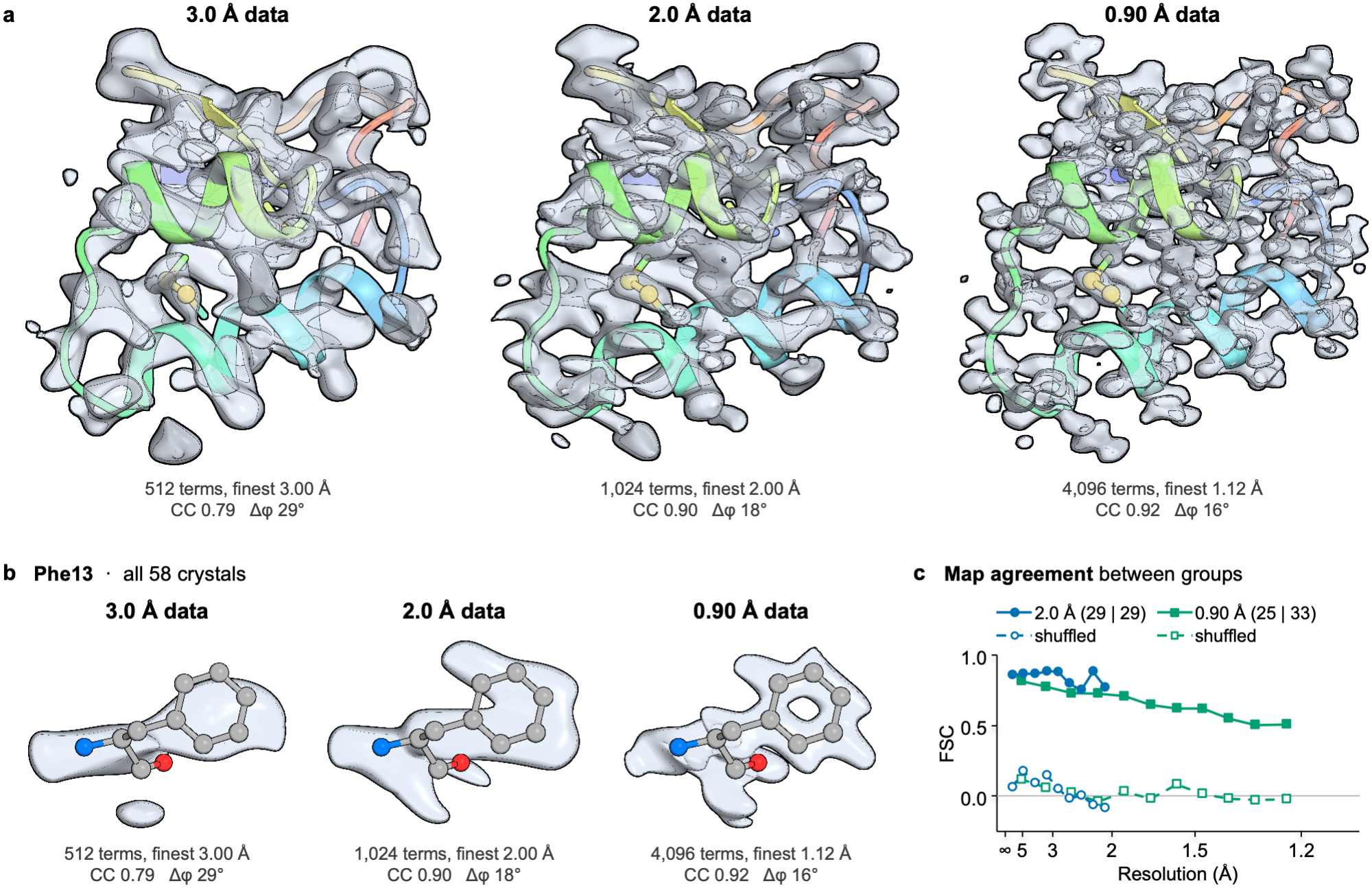
Dynamical phasing of the protein crambin. **a**, Maps phased from random starts using one sweep from each of 58 crystals (P2_1_). We cut the data to 3.0, 2.0 and 0.90 Å before merging. The finest reflection in the last map was at 1.12 Å. **b**, Phe13 in the same maps. **c**, Fourier shell correlation between independently phased groups of 29 and 29 crystals (2 Å) or 25 and 33 crystals (0.90 Å input). Dashed lines with open symbols show shuffled controls. Maps are contoured at 1σ within 1.6 Å of the 9PIS atoms. CC and Δφ give the map correlation and amplitude-weighted mean phase error against 9PIS.

Could the high-resolution spots be helping us phase the crystals? We went back to the original frames, masked the detector beyond 2 Å, and ran spot finding, indexing and integration again. The two maps phased independently from 28 and 26 crystals still agreed well (CC 0.783 across 927 common reflections). After shuffling, the CC dropped to 0.085.

Using all 58 crystals, we phased crambin from data cut to 3.0, 2.0 and 0.90 Å (Fig. 4a,b). We selected 512, 1,024 and 4,096 reflections, respectively, by coupling strength. The map CCs against 9PIS on the same reflections were 0.786, 0.901 and 0.915. The finest reflection in the last map was at 1.12 Å. We could make out the ring of Phe13 (Fig. 4b). We phased the 0.90 Å data again in two groups of 25 and 33 crystals. The two maps agreed at CC 0.733 over 3,220 common reflections (Fig. 4c).

We could also turn the experiment around. Using phases from 25 crambin crystals, we predicted which way the intensities should change in the other 33. The score was positive for all 33 crystals. When we inverted the map, the sign reversed for every crystal. We were much better at predicting the direction of the change than its size. At the calculated interference strength, the pooled weighted squared error decreased by only 0.20%.

### Can we determine the space group?

We knew the space groups ahead of time. Even for treosulfan the patents gave us the space groups of both forms.^29,30^ Multiple scattering can put intensity into systematically absent reflections, making it hard to identify a screw axis. In conventional phasing we can test space groups with programs such as SHELXT^4^ and Phaser.^34^ A screw translation can change the sign of a contribution to the interference. Could the diffraction score itself tell us where the screw axes were?

For the tilted L-tyrosine data at 1.0 Å we started with a primitive orthorhombic lattice and point group 222. We tested all eight ways of assigning a twofold rotation or a twofold screw to each of the three axes. P2_1_2_1_2_1_ gave the highest diffraction score and was the only assignment for which we could identify all the nonhydrogen atoms. The map correlations were not even close. We obtained 0.842 for P2_1_2_1_2_1_ and 0.093–0.110 for the other seven assignments. When we ignored the symmetry and tried to solve tyrosine in P1, we were unsuccessful at both 1.0 and 1.5 Å.

For thiostrepton, we had supplied the hand of the screw axis when we chose P4_3_2_1_2. Could we have determined it from the data? We went back to three crystals at 2 Å and tried all eight primitive tetragonal space groups in point group 422. We used the same 777 reflections in each case. P4_3_2_1_2 gave the highest diffraction score in all four searches. All five sweeps of a fourth crystal favored this map over its mirror image.

### How low in resolution can we go?

In single-wavelength anomalous X-ray diffraction phasing, for example, we often cut the data for substructure solution where the anomalous differences become unreliable.^35^ Here we ran into a rather interesting problem. A 2 Å spot can carry information about the phase of a 5 Å reflection. We can throw out the 2 Å spot, but we cannot undo the scattering that already took place in the crystal. We went back and calculated how often the strongest path into a spot we kept involved a reflection we had thrown out by data truncation. When we cut our 0.90 Å crambin data to 2 Å, this happened for 7% of the observations. At 3, 4 and 5 Å the fraction rose to 26, 55 and 74%, respectively. At 2 Å we were already at 72% and 70% for the two treosulfan collections. We got as far as 5 Å for thiostrepton. Where we lose the map depends in part on which scattering paths we can still account for at a given cutoff.

## Discussion

When we measure the same reflection on several crystals, we usually want the intensities to agree. In this work it was the differences between them that allowed us to phase the structures. We can get these differences by tilting the beam for another pass or simply by moving to the next crystal. For tyrosine the two approaches gave nearly identical map correlations at 0.70 Å. We could go a little lower in resolution with the tilts. For thiostrepton, tilting the beam let us phase the molecule from a single crystal using just three sweeps. A single continuous rotation sweep per crystal is already a common way to collect electron diffraction data. Many labs may have collected the data they need to try this. We did not collect a single new diffraction pattern to phase the crambin data.

For radiation-sensitive samples, the appeal of a single pass per crystal is obvious. We used a fluence of 0.456 e^−^/Å^2^ per rotation sweep in the tilt series, or 2.28 e^−^/Å^2^ for five passes. If needed, it is possible to illuminate fresh areas of the same crystal or lamella for successive sweeps at different tilts. Tilt-resolved precession^36,37^ or sufficiently fine sampling of individual rocking curves might let us extract several measurements from a single rotation. The question in each case is how much of the change in intensity we can measure before the crystal is damaged.

We may have made phasing at low resolution particularly difficult by cutting our data. Could we phase a protein complex that diffracts only to 4.5 Å? Cutting our crambin data to 4.5 Å would answer a different question. In one case, the higher orders may scatter very little. In the other, we know they scattered and we threw away the measurements. The phasing signal is present in the measured spots, so truncating any resolution ranges removes information. We suspect the signal will be retrievable where the data are significant. It is possible that dynamical phasing is viable at potentially any resolution.

In X-ray crystallography we often start with quite poor phases. Density modification and phase extension can turn these initial maps into ones we can build into. Here we stopped after the phase search so that we could see what the diffraction measurements themselves gave us. How much better could we make these maps by refining the amplitudes and phases together against the individual observations, still without putting in any atoms? With enough crystals we can already calculate two maps independently and calculate, shell by shell, how well they agree, much as we do in single-particle cryogenic electron microscopy.^38,39^ We can do this before we have a model to refine or a free R factor to report.^40^

Could the scattering also tell us something about reflections we never measured? Two recorded beams can differ by a scattering vector beyond the measured resolution. The structure factor for that difference enters the dynamical calculation.^41^ In the free lunch method, one extrapolates unmeasured amplitudes and phases.^42^ Here we could ask whether the interference we measured supports those extra terms. We would like the first result of an electron diffraction experiment to be a map. We could then build a model into it, much as we do in cryo-EM, and determine how well that model explains what we measured rather than wonder if the atom is there. Electron diffraction data can be experimentally phased using only dynamical electron scattering, and this appears to be true regardless of if the crystal is a material or protein.

## Methods

### Materials and sample preparation

We purchased L-tyrosine, L-histidine hydrochloride monohydrate, thiostrepton and treosulfan from Sigma and used them without further purification. We prepared 300-mesh copper grids with lacey or continuous carbon supports (Ted Pella or Electron Microscopy Sciences) as described previously.^12,31^ For both treosulfan collections we dissolved the powder in ethyl acetate, allowed the solution to evaporate slowly in a vial, placed a grid in the vial and shook it to transfer the crystals to the grid. The crambin preparation was described previously.^32^

### Electron diffraction data collection

We collected the new tilt series on a Thermo Fisher Scientific Glacios transmission electron microscope operating at 200 kV (wavelength 0.0251 Å), with the specimen cooled to approximately 90 K. We used SerialEM^43,44^ and a Falcon 4 direct electron detector in integrating mode. We screened the grids using low-magnification montages (115×), collected montages of selected grid squares at 380× and tested individual crystals for diffraction with a 1 s exposure.

On every crystal we set the eucentric height, turned the stage to the starting angle and switched into diffraction mode. Continuous rotation movies were recorded without a beam stop, usually over −45° to +45° in 60 s at 0.1–0.3° per frame. Between passes we brought the stage back to the starting angle, moved the beam tilt using the x deflector and ran the sweep again. The nominal settings ran in the order 0, −20, +20, −10 and +10 mrad for thiostrepton and histidine, and −20, −10, 0, +10 and +20 mrad for tyrosine. Diffraction geometry came from the orientation of each indexed sweep.

### Measurements used for phasing

For thiostrepton, we set aside one crystal for a separate diffraction test. The other six crystals gave two groups of 14 and 15 sweeps. For the single-crystal comparison we used the first sweep, the first three sweeps and all five sweeps of the same crystal. The 13 single sweeps of tyrosine included the zero-setting sweep of each of the five tilt series. Eleven sweeps had a wavelength of 0.02508 Å and two had a wavelength of 0.01969 Å. For histidine we combined 25 sweeps from five crystals with 12 single sweeps from two earlier collections. We used two treosulfan collections of 55 and 27 sweeps. For crambin we used the 58 single sweeps from the original structure determination.^32^

### Data processing

We converted Falcon 4 movies to miniCBF format as described previously.^45^ We used DIALS summation intensities for the small molecules and thiostrepton^46,47^ and the published XDS profile integrations for crambin.^32,48^ For the kinematic comparisons we scaled and merged the data and exported them in SHELX HKLF 4 format for refinement with SHELXL^49^ (Supplementary Tables 2–4). For dynamical phasing we merged intensities to estimate amplitudes and retained the individual measurements for phasing.

In the separate crambin control we masked out detector pixels beyond 2 Å and reran spot finding, indexing and integration in XDS (build 20260616). We gave XDS an approximate unit cell and space group P2_1_, and sorted out indexing ambiguities separately in each group. Four sweeps failed beam-position or header checks, so we were left with 28 and 26 crystals.

### Unmerged observations and symmetry

We set the resolution limit in the unit cell of each sweep before estimating amplitudes or computing scattering paths. For the low-resolution thiostrepton and crambin experiments we also applied the cutoff in the common cell. For crambin we used pairwise intensity correlations to resolve the indexing ambiguity between (*h, k, l*) and (*h*, −*k*, −*l*). We omitted systematic absences for the space group under consideration. We retained weak and negative intensities that passed the integration and geometry filters.

For each observation *j* we recorded the intensity *y*_*j*_, uncertainty *σ*_*j*_, crystal, sweep, rotation angle and orientation matrix. We assigned the observation to a unique reflection family *o*_*j*_. All symmetry equivalents and Friedel mates used a single phase variable with the proper sign and phase shift. We fitted amplitudes and scales separately for each collection and combined the contributions from all collections in one phase search.

### Amplitudes and dynamical extinction

We first estimated structure factor amplitudes without phases. We alternately fitted nonnegative intensities and smooth frame scales for each sweep using the single-scattering approximation. We set the absolute scale using the unit-cell composition and electron scattering factors.^50^ For treosulfan and the 0.70 Å single-pass tyrosine data, we approximated the scattering power of the unit cell by that of 32 and 55 carbon atoms, respectively. Where indicated in the collection settings, we pulled uncertain intensities towards their resolution-shell expectation. In the first treosulfan collection the first sweep of each of the 11 crystals supplied the amplitudes. The other 44 sweeps contributed measurements of those same reflection families.

We then estimated how bright each spot should be in the absence of a known phase set. For the small molecules and thiostrepton we calculated many-beam Bloch-wave intensities^16,51^ for two symmetry-compatible random phase sets and their inverses. We subtracted the fitted linear and quadratic interference terms and averaged the remainder. For crambin we used the analytical two-beam extinction profile averaged over a gamma distribution of thicknesses with shape parameter two. In both cases we fitted the thickness distribution and smooth scale factors for each sweep.

Let *b*_*j*_ be the resulting intensity including the frame scale *c*_*j*_. We fitted a multiplier *m*_*o*_ shared by all observations of reflection family *o* in the collection. The expected intensity and residual were

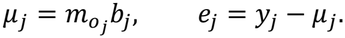

### Three-beam interference

For each observed **g** we included the transmitted beam, the diffracted beam and up to 34 intermediate beams **h**. Within the excitation window we ranked candidates by |*U*_**h**_|^2^/(|*S*_**h**_| + 10^−5^), where *U* is the potential coefficient and *S* is the excitation error in Å^−1^. We required amplitudes for both **h** and **g** − **h**. On every path we integrated the three-beam intensity across the rocking curve and the fitted thickness distribution, then averaged over 15 equally spaced transverse orientations across ±3 mosaic standard deviations using Gaussian weights.

We evaluated each path at four triplet phases spaced a quarter cycle apart. These calculations give the strength and phase offset of the first harmonic. Here *C*_*j,p*_ includes the sweep calibration factor defined in the Supplementary Methods. The contribution of path *p* is

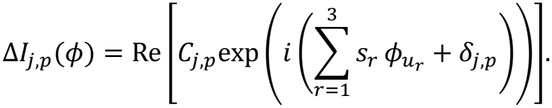

Here *u*_*r*_ are the indices of the three unique reflections, *s*_*r*_ are their phase signs and *δ*_*j,p*_ is the total symmetry phase shift. We imposed no preferred value of the triplet phase.

For the cutoff analysis we identified the path with the largest |*C*_*j,p*_| in the full-resolution calculation for each working observation retained at the cutoff. We counted the observation once if either **h** or **g** − **h** was missing from the truncated reflection list. We used the full data only to count these paths. The truncated phase searches included a path only if both transfers were present within the cutoff. We used no fitted phases for this count.

### Weighting and scale correction

A small error in an amplitude can change all the predicted intensities of one reflection in the same direction. We wanted to score the changes from one observation to the next. We therefore removed the part of the residual that could be explained by changing that reflection’s scale.

We started with the measurement variance plus a fractional error term (0.14*μ*_*j*_)^2^. We adjusted this variance for the observed scatter within sweep, resolution and signal-strength classes. We added 30% of the estimated interference variance and downweighted outliers. With adjusted variance *v*_*j*_ and Coefficients 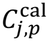 from the calibration grid, the working precision was

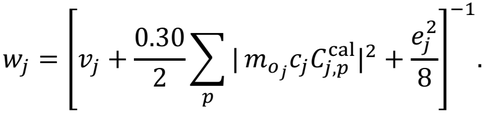

We set the precision to zero for observations excluded from the phase score. These observations could contribute to amplitude and scale estimation. To allow for correlated errors among repeats on the same crystal, we grouped measurements of the same reflection on the same crystal in *G*_*j*_. With fractional error *τ* = 0.24, the precision operator acting on a vector *z* was

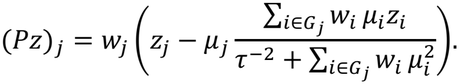

For each reflection family *O*_*j*_ we removed the scale contribution and calculated the residual weights

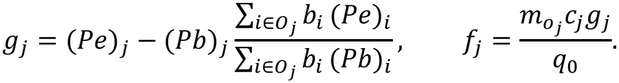

Here 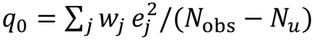, where N_obs_ and N_u_ are the numbers of working observations and unique reflection families in the collection. A reflection measured only once gives no direct contrast after this correction. Its phase can still affect the intensities of other spots.

### Scoring the phases

We maximized the initial rate at which adding calculated interference improved the weighted fit to the observations. We combined paths with the same signed sum of phases *θ*_*α*_, conjugating the coefficients for opposite sums. The resulting score was

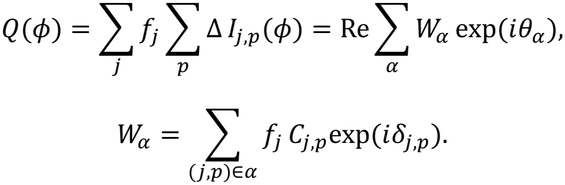

We calculated the coefficients once. In the two groups of 29 crambin crystals at 2 Å, the sine terms accounted for 89.9% and 89.1% of the sum of the squared coefficient magnitudes, calculated as ∑_*α*_ ( Im *W*_*α*_)^2^/ ∑_*α*_ | *W*_*α*_|^2^. To change one phase we updated every term in which it appeared, regardless of its position in the scattering path. We did not have to diagonalize the Bloch matrix again.

### Phase search and selection

Reflections were ranked according to their calculated coupling. For each one we totaled the squared path responses, factoring in measurement precision and the effect of fitting individual family scales. We then dropped the weakest reflection together with every path containing it, recomputed those sums and kept going until none remained. Reading that list backwards gave a strongly coupled set of reflections to begin the search.

We searched the first quarter of the ordered list, then half and finally all the requested reflections. For crambin we restricted the searches shown in Fig. 4 to 512, 1,024 or 4,096 reflections before applying this procedure. The treosulfan map in Fig. 3d uses the first quarter of the ordering and the phases from the completed 2,424-reflection search.

We drew the starting phases uniformly over a full cycle for acentric reflections and from the two allowed values for centric reflections. During simulated annealing^52^ we chose among trial angles using Boltzmann weights. For each search listed in Supplementary Table 1, we chose the trial with the highest final diffraction score. We used reference structures to develop the method and to evaluate the resulting maps. No reference coordinates or phases entered the search or the choice of trial.

For the full thiostrepton series in **Fig. 1f** we used 192 starts per cutoff for each of the measured and shuffled data. For **Fig. 2** we used 768 starts per measured map and 384 per control. For **Fig. 3** we used 768 measured and 384 shuffled starts. For the 58-crystal crambin maps we used 192, 96 and 32 starts per condition at 3.0, 2.0 and 0.90 Å, respectively. Each 29-crystal group used 768 starts per condition. The 25- and 33-crystal groups each used 32.

### Map calculation

We Fourier transformed the estimated amplitudes with the selected phases. For the confidence-weighted maps we held the other phases fixed and calculated the strength *a*_*u*_ of the local phase dependence. For acentric terms this was the magnitude of the first harmonic. For centric terms we used half the absolute score difference between the allowed phases. With *x* = 0.1441*a*_*u*_, the display weights were *I*_1_(*x*)/*I*_0_(*x*) for acentric terms and tanh(*x*) for centric terms, where *I*_*n*_ is the modified Bessel function of the first kind.^53^ We estimated the scale of 0.1441 from the agreement between two independently phased groups of thiostrepton crystals (Supplementary Methods). We weighted the amplitudes only after choosing the trial. The phases stayed the same.

### Shuffled controls

From every measurement we subtracted its expected intensity and divided the difference by the estimated uncertainty. Those values were then permuted among repeat measurements of the same reflection inside each collection, keeping working and excluded observations apart. Next we multiplied each value by the uncertainty of the observation it landed on and added back that observation’s expected intensity, updated the weights and ran the phase search again in the original reflection order.

### Comparing maps

We calculated map correlations from the complex Fourier coefficients before masking or carving the displayed maps. For coefficients *X* and *Y* on a common set of indices the correlation was

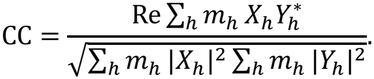

Here *m*_*h*_ is the symmetry multiplicity for reference comparisons and the crambin splits. We gave each common unique index equal weight for the thiostrepton split. For reference comparisons, we aligned symmetry-allowed origins in the stated hand and weighted absolute phase differences by the calculated reference amplitudes. We used the deposited structures 9CQ0 for thiostrepton and 9PIS for crambin, and separately refined structures for the small molecules. For treosulfan we matched the 16 highest symmetry-distinct peaks one to one to the nonhydrogen sites, allowing a tolerance of 0.30 Å.

### Independent crystal groups

We divided the crystals into two groups before merging. For each group we fitted the baseline, calculated the interference terms and searched for phases independently from random starts. For the overall comparison we aligned the maps using all common reflections. For the finer resolution comparison we aligned them using only reflections at 3 Å and coarser. We then compared the remaining common reflections without moving or inverting either map.

### Thiostrepton space groups

We excluded reflections systematically absent in any of the eight groups. For each space group we ran four sets of 128 starts on three crystals. In each set we retained the 32 highest-scoring trials by Q and fitted the interference strength on those crystals. We calibrated the scale and thickness of a fourth crystal separately. We compared the selected map and its mirror image on 9,312 other observations from this crystal using identical weights and an interference multiplier of 0.50.

### Intensity prediction across crystals

We fixed the 4,096 phases from the search of 25 crystals and calculated the interference for the other 33 crystals with their respective amplitudes, scales and thicknesses. We evaluated the direction of the effect by the sign of each crystal’s contribution to the projected interference score. We evaluated the magnitude by comparing the weighted squared residuals before and after adding the calculated interference at unit strength. We recalculated with the phases reversed, all other parameters the same.

## Software

We used Sspence for dynamical phasing. We named it after the late John Spence, misspelled his name, pronounced it “suspense” and left it that way. AI coding assistants from OpenAI, Anthropic and Google helped implement, refactor and test the code. We checked it against analytical identities and reference calculations.

## Data availability

The reference structures for thiostrepton and crambin are available from the Protein Data Bank under accession codes 9CQ0 and 9PIS.^28,33^ We will deposit the new diffraction measurements, phased maps and map coefficients in Zenodo and the refined small-molecule structures with the Cambridge Crystallographic Data Centre.

## Code availability

We will release Sspence, run settings and reproduction instructions under the MIT license at https://github.com/Martynowycz-Lab/Sspence.

## Acknowledgements

We thank Shawn Szczygiel and Jyotika Roy Barman for their careful reading of the manuscript. The Martynowycz lab was supported by funds from the Community Foundation for Greater Buffalo and the Louis K. Sklarow Trust. We used large language models from Anthropic, OpenAI and Google for translation, editing and critical review of our arguments. The authors conceived and wrote the paper, reviewed and verified the content and take responsibility for the work.

## Author contributions

D.R.H., T.L.-B., P.C.R.V., K.A.S. and M.W.M. prepared the samples and collected and processed the data. M.W.M. conceived and directed the project, derived the mathematical models and developed Sspence with AI assistance and software contributions from D.R.H. and T.L.-B. All authors designed figures, discussed the results and wrote and revised the manuscript.

## Competing interests

The authors declare no competing interests.

## Supplementary information

The Supplementary Methods and Supplementary Tables 1–4 accompany this article.

## Notes

### Competing Interest Statement

The authors have declared no competing interest.

