## Supplementary Information for "Experimental Phasing by Dynamical Electron Diffraction"

[#]These authors contributed equally to this work.
[*]Correspondence to mmartyno@buffalo.edu


**Dynamical phasing.** We used the merged intensities to estimate the amplitudes. We used the differences among measurements of the same reflection to find the phases.

**Measurements.** We used DIALS summation intensities[1,2] for the small molecules and thiostrepton and XDS profile intensities[3] for crambin.[4,5] We applied the resolution cutoff to each sweep after integration and before merging. We excluded systematic absences and measurements with nonpositive uncertainties. We kept negative intensities. We required at least 90% partiality for DIALS observations.

**Amplitudes.** We alternately fitted a nonnegative intensity for each reflection and a smooth scale for each sweep. Where specified, we pulled uncertain estimates towards the mean in their resolution shell. Before Wilson scaling[6] we set a lower bound of 0.3 times the estimated standard error on each merged intensity. We used the unit-cell composition and electron scattering factors[7] for this calculation. For treosulfan and single-pass tyrosine at 0.70 Å we used the scattering equivalents of 32 and 55 carbon atoms per unit cell, respectively. Different collections shared phases but had separate amplitudes.

**Baseline.** We fitted one multiplier $m_u$ for each family $u$ of symmetry equivalents and Friedel mates in a collection. For an observed intensity $y_j$, we combined the dynamical baseline $B_j$ with the frame scale $c_j$. The residual contains interference, measurement noise and errors in the fit.

$$b_j = c_j B_j, \qquad \mu_j = m_u b_j, \qquad r_j = y_j - \mu_j$$

We calculated excitation errors from the scan geometry and integrated rocking curves as in GROND.[8] For the small molecules and thiostrepton we calculated many-beam intensities[9,10] for two symmetry-allowed random phase sets and their inverses. We subtracted the fitted linear and quadratic interference terms and averaged the remainder to obtain $B_j$. We fitted a thickness distribution per sweep. For crambin we averaged the two-beam intensity over a gamma distribution of thicknesses (shape 2). We tested mean thicknesses t of 250, 400, 630, 1,000, 1,580, 2,500 and 3,970 Å with a penalty of $3[\ln(t/1,000\ Å)/0.78]^2$. Removing the penalty gave map correlations with 9PIS of 0.902 at 2 Å and 0.806 at 3 Å.

**Interference.** A wave reaches **g** directly or through **h**. We ranked intermediate beams within the excitation window by $|U_{\mathbf{h}}|^2/(|S_{\mathbf{h}}| + 10^{-5}\ \text{Å}^{-1})$, where $U_{\mathbf{h}}$ is the potential coefficient and $S_{\mathbf{h}}$ the excitation error. We required measured amplitudes for both transfers and kept up to 34 paths. For each path $p$ we calculated the three-beam intensity $J$ at four triplet phases. We summed the first harmonics to estimate the intensity change $x_j$.

$$\Phi_p = \varphi_{\mathbf{h}} + \varphi_{\mathbf{g-h}} - \varphi_{\mathbf{g}}$$

$$2C_{jp} = [J(0) - J(\pi) - i\{J(\pi/2) - J(3\pi/2)\}]$$

$$x_j(\varphi) = m_u \, c_j \, a_j \sum_p Re[C_{jp} e^{i \Phi_p}]$$

We averaged $J$ across 15 equally spaced transverse orientations between ±3 mosaic standard deviations using Gaussian weights. Then we fitted the sweep factor $a_j$ to the random-phase calculations. For crambin $a_j = 1$. We included the symmetry signs and phase shifts in $\Phi_p$. Inverting the phases changes the sign of the sine term and leaves the cosine term unchanged.

#### Scoring and selecting phases

**Score.** For each reflection family $u$ in collection $d$, we removed the part of the predicted interference that could be explained by a change of scale. With $P$ the inverse covariance matrix, we used

$$R = P - \frac{(Pb)(Pb)^T}{b^T Pb}$$

$$Q(\varphi) = \sum_d \frac{1}{q_d} \sum_u r_{du}^T \, R_{du} \, x_{du}(\varphi)$$

Here $q_d$ is the sum of weighted squared residuals divided by the number of working observations less the number of families. Since $Rb = 0$, a reflection measured only once gives no direct contrast. Its phase can still affect other reflections.

**Interpretation.** Adding a fraction $\lambda$ of the predicted interference reduces the weighted squared error by $2\lambda \, Q - \lambda^2 \, H$, where $H$ is obtained from $Q$ by replacing $r$ with $x$. The slope at zero interference is $2Q$. We maximized this slope. We grouped paths by their signed sum of independent phases $\Phi_\alpha$, conjugating the coefficients for opposite sums.

$$Q(\varphi) = Re \sum_\alpha W_\alpha \, e^{i \Phi_\alpha}$$

$$W_\alpha = \sum_{(j,p) \in \alpha} f_j \, C_{jp} e^{i \delta_{jp}}$$

Here $f_j = m_u \, c_j \, a_j (Rr)_j / q_d$ and $\delta_{jp}$ is the phase shift due to the symmetry translations in $\Phi_p$. The main text includes the sweep factor in the path coefficient. Here we write it separately. Only the phases change during simulated annealing.[11] We do not have to repeat the Bloch-wave calculations.

**Weights.** We allowed repeats on the same crystal to share a fractional error within each reflection family.

$$(P^{-1})_{jk} = \frac{\delta_{jk}}{w_j} + (0.24)^2 \mu_j \mu_k \delta_{l(j),\, l(k)}$$

Here $l(j)$ identifies the crystal and $\delta_{jk}$ is the Kronecker delta. We scaled $\sigma_j^2 + (0.14\,\mu_j)^2$ by the observed scatter within sweep, resolution and intensity classes. We added 30% of the estimated interference variance and one eighth of the squared residual. The reciprocal gave the weight for each observation. We excluded about 10% of the observations from the phase score. They could still contribute to the amplitude estimates.

**Search.** For each reflection we added up the squared path responses, factoring in measurement precision and the effect of fitting the family scale. We dropped the weakest reflection and its paths, recalculated the sums and repeated. Reversing that order, we searched the first quarter, then half and finally all requested reflections, keeping only paths inside the active set at each step. With every other phase held constant, the score for one phase is

$$Q(\theta) = Q_0 + Re[Ae^{i\theta} + De^{2i\theta}].$$

The second harmonic arises when a phase appears twice in a path. Starting from random phases, we sampled angles with probabilities proportional to $e^{[Q(\theta)/T]}$. We tried the current angle, two nearby angles and eight equally spaced angles with a random offset. For centric reflections we tried only the two allowed phases. We lowered the temperature geometrically over 1,200 sweeps for the first set and 95 for each larger set. We finished each stage with ten greedy sweeps. For the searches in Supplementary Table 1 we chose the trial with the highest final $Q$.

**Maps.** We used no coordinates, direct-methods phase probabilities or density modification. We exported $|F_u|e^{-i\varphi_u}$ in the crystallographic convention. We compared the thiostrepton maps with 9CQ0.[12] For the weighted thiostrepton and treosulfan maps we multiplied the amplitudes by $I_1(k) / I_0(k)$ for acentric phases and $\tanh k$ for centric phases.[13] We used $k = 0.1441\,/A/$, taking the absolute projection of $A$ onto the allowed axis for centric phases. For the treosulfan core we retained the first 606 of the same 2,424 phases in response order. We matched the 16 highest distinct peaks one to one to nonhydrogen sites within 0.30 Å.

**Where did 0.1441 come from?** We split the six thiostrepton crystals into two groups of three and phased each group independently. We aligned the maps using reflections at 3 Å and coarser. In ten resolution shells at 1.2 Å and again at 2 Å, we calculated the mean cosine of the phase differences, c, weighted by the product of the two amplitudes. We set negative values of c to zero. In each shell we chose the scale so that the mean weight in the combined map, weighted by $|F|^2$, equaled $\sqrt{[2c/(1 + c)]}$. The median of the 20 estimates was 0.1441. We used the same value for treosulfan.

#### Supplementary Table 1. Dynamical phase searches

The map sizes follow the order of the input cutoffs. Data and Shuffle give the total number of random starts per cutoff for measured and shuffled data. The finest of the 4,096 selected crambin terms was at 1.12 Å. For the thiostrepton split we used three crystals per group (14 and 15 sweeps) and 192 starts per group per condition at 1.2 and 2 Å. For crambin we used 32 starts per condition in each of the 25- and 33-crystal groups at 0.90 Å.

| Sample | Crystals | Sweeps | Input (Å) | Map terms | Data | Shuffle |
|---|---|---|---|---|---|---|
| Thiostrepton | 6 | 29 | 1.2 / 2 / 3 / 5 | 3337 / 777 / 253 / 62 | 192 | 192 |
| L-Tyrosine, tilts | 5 | 25 | 0.70 / 1.60 | 1519 / 158 | 768 | 384 |
| Tyrosine, single pass | 13 | 13 | 0.70 / 1.40 | 1640 / 230 | 768 | 384 |
| Tyrosine, one crystal | 1 | 5 | 0.70 / 1.00 | 1017 / 429 | 768 | 384 |
| L-Histidine·HCl·$H_2O$ | 17 | 37 | 0.61 / 1.20 | 2042 / 368 | 768 | 384 |
| Treosulfan | 20 | 82 | 0.60 | 2424 | 768 | 384 |
| Crambin | 58 | 58 | 0.90 | 4096 | 32 | 32 |
| Crambin | 58 | 58 | 2.00 | 1024 | 96 | 96 |
| Crambin | 58 | 58 | 3.00 | 512 | 192 | 192 |

**Single-crystal fit (Fig. 1d).** The five-tilt example used 32 beams and three transverse orientations at 2 Å. In each of four groups of 512 starts we rescored the top quarter by maximizing $2\lambda Q - \lambda^2 H$ over $0 \le \lambda \le 1$. We aligned origins and took the circular mean of the four winning phases for each reflection. The map and its inverse used the same multiplier fitted on the other families. All five observations contributed to phasing.

**Shuffle.** For every measurement we took the residual from its expected intensity and divided by the estimated error. We scrambled those standardized values among observations of the same reflection inside each collection, keeping working and excluded data apart. Each scrambled value was multiplied by the error of its new spot and added back to the expected intensity there. We then updated the weights and ran the phase search again. For thiostrepton at 5 Å we repeated this with 20 fresh starting phase sets and 20 more shuffles, saving the top-scoring map from 192 starts each time. Against 9CQ0[12], unweighted map correlations ran 0.809–0.862 for real data and 0.015–0.511 after shuffling.

**Validation.** We tested inversion separately and aligned maps by allowed origin shifts. We calculated CC as the real part of the normalized complex inner product. We weighted by symmetry multiplicity for reference comparisons and crambin half-maps, and equally by common index for the thiostrepton split. We weighted absolute wrapped phase errors by $|F_{calc}|$. At 2 Å we independently phased two groups of 29 crambin crystals with 768 starts per group per condition, aligned 388 common terms at 3 Å and coarser and tested the other 517. At 0.90 Å we scored the phases from 25 crystals on the other 33, using the latter group’s amplitudes and geometry. At unit strength the predicted change reduces the squared error only if $2Q > H$.

**Supplementary Table 2. Data collection and kinematic refinement of tyrosine and histidine**

| Parameter | L-Tyrosine<br>five passes | L-Tyrosine<br>one pass | L-Histidine<br>$HCl·H_2O$ |
|---|---|---|---|
| **Data collection and merging** | | | |
| Crystals / sweeps | 5 / 25 | 13 / 13 | 17 / 37 |
| Space group | $P\ 2_1\ 2_1\ 2_1$ | $P\ 2_1\ 2_1\ 2_1$ | $P\ 2_1\ 2_1\ 2_1$ |
| Wavelength (Å) | 0.02508 | 0.02508<br>0.01969 | 0.02508 |
| a (Å) | 5.9287 | 5.9191 | 6.9403 |
| b (Å) | 6.9333 | 6.9437 | 8.9914 |
| c (Å) | 21.2377 | 21.3027 | 15.4365 |
| α, β, γ (°) | 90, 90, 90 | 90, 90, 90 | 90, 90, 90 |
| Resolution (Å) | 21.24–0.70<br>(0.71–0.70) | 21.30–0.70<br>(0.71–0.70) | 15.44–0.61<br>(0.62–0.61) |
| Observations | 97,377 (1,421) | 48,463 (857) | 156,803 (302) |
| Unique indices | 1,554 (61) | 1,594 (64) | 2,147 (40) |
| Multiplicity | 62.66 (23.30) | 30.40 (13.39) | 73.03 (7.55) |
| Completeness (%) | 99.30 (89.71) | 100.00 (100.00) | 84.73 (32.00) |
| $\langle I/\sigma(I)\rangle$ | 29.9 (5.0) | 44.6 (8.4) | 49.8 (1.5) |
| $CC_{1/2}$ | 0.918 (0.887) | 0.996 (0.751) | 0.999 (0.617) |
| $R_{merge}$ | 1.133 (13.597) | 0.428 (2.872) | 0.363 (n.d.) |
| $R_{meas}$ | 1.144 (14.047) | 0.436 (2.990) | 0.365 (n.d.) |
| $R_{pim}$ | 0.148 (3.318) | 0.078 (0.817) | 0.038 (n.d.) |
| **Kinematic refinement in SHELXL** | | | |
| Resolution (Å) | 10.62–0.70 | 10.65–0.70 | 7.77–0.61 |
| Friedel-merged families | 1,532 | 1,570 | 2,125 |
| Reflections, all / observed | 2,612 / 1,424 | 2,662 / 1,663 | 3,696 / 2,953 |
| Parameters / restraints | 121 / 0 | 121 / 0 | 120 / 0 |
| Non-H / H sites | 13 / 11 | 13 / 11 | 13 / 10 |
| $R_1$, all / observed | 0.1620 / 0.1072 | 0.1261 / 0.0982 | 0.1923 / 0.1584 |
| $wR_2$, all | 0.2905 | 0.3184 | 0.3950 |
| Goodness of fit | 1.072 | 1.130 | 1.287 |
| Maximum shift / s.u. | 0.002 | 0.009 | 0.004 |
| NPD / possible split sites | 0 / 0 | 0 / 0 | 0 / 0 |

Values in parentheses are outer-shell numbers. DIALS[1,2] merging stats use summation intensities with Friedel mates merged together. In SHELXL[14] we counted reflections as observed when $F_o > 4\sigma(F_o)$. R factors are written as fractions. We leave out merging ratios with a negative intensity sum (n.d.). NPD means nonpositive definite displacement tensors.

Five zero-tilt sweeps are common to the two tyrosine sets. Eleven single sweeps used 0.02508 Å and two used 0.01969 Å. We used 0.02508 Å in SHELXL and kept Friedel mates separate. For histidine we scaled the 25 tilt-series and 12 archived sweeps without decay correction. We omitted the two water H atoms because their positions were unclear at 1σ.

### Supplementary Table 3. Data collection and refinement of thiostrepton and treosulfan

| Parameter | Thiostrepton | Treosulfan |
| --- | --- | --- |
| **Data collection and merging** | | |
| Crystals / sweeps | 6 / 29 | 18 / 57 |
| Space group | $P\ 4_3\ 2_1\ 2$ | $P\ 2_1$ |
| Wavelength (Å) | 0.02508 | 0.02508 |
| a (Å) | 26.5103 | 5.6859 |
| b (Å) | 26.5103 | 9.0725 |
| c (Å) | 27.3089 | 11.3994 |
| α, β, γ (°) | 90, 90, 90 | 90, 96.359, 90 |
| Resolution (Å) | 27.31–1.05 (1.07–1.05) | 11.33–0.60 (0.61–0.60) |
| Observations | 975,006 (48,214) | 163,479 (124) |
| Unique indices | 4,923 (234) | 2,611 (37) |
| Multiplicity | 198.05 (206.04) | 62.61 (3.35) |
| Completeness (%) | 100.00 (100.00) | 87.79 (25.00) |
| $\langle I/\sigma(I)\rangle$ | 12.7 (1.5) | 14.3 (0.3) |
| $CC_{1/2}$ | 0.998 (0.265) | 0.934 (0.045) |
| $R_{merge}$ | 2.072 (84.402) | 0.627 (n.d.) |
| $R_{meas}$ | 2.077 (84.611) | 0.635 (n.d.) |
| $R_{pim}$ | 0.146 (5.884) | 0.083 (n.d.) |
| **Kinematic refinement in SHELXL** | | |
| Resolution (Å) | 19.02–1.05 | 11.33–0.60 |
| Friedel-merged families | 4,890 | 2,604 |
| Reflections, all / observed | 4,890 / 3,704 | 2,604 / 1,716 |
| Parameters / restraints | 1,028 / 1,955 | 150 / 1 |
| Non-H / H sites | 114 / 85 | 16 / 14 |
| $R_1$, all / observed | 0.2258 / 0.2043 | 0.2048 / 0.1395 |
| $wR_2$, all | 0.4773 | 0.4275 |
| Goodness of fit | 2.021 | 1.576 |
| Maximum shift / s.u. | 0.000 | 0.003 |
| NPD / possible split sites | 0 / 7 | 0 / 0 |

Values in parentheses correspond to the outer resolution shell. Merging statistics from DIALS[1,2] are based on summation intensities with grouped Friedel mates. In SHELXL[14], reflections are counted as observed when $F_o > 4\sigma(F_o)$. All R factors are given as fractions, merging ratios with a negative sum of intensities are left out (n.d.), and NPD means nonpositive definite displacement tensors.

We merged Friedel mates for SHELXL. We phased thiostrepton to 1.20 Å and refined the deposited structure (PDB 9CQ0)[12] to 1.05 Å with geometry restraints. We phased treosulfan using 82 sweeps from 20 crystals. The cell and merging statistics here describe the 57 sweeps from 18 crystals used for refinement. For Fig. 3 we used the comparison model refined after excluding ten damaged sweeps. The peak counts were unchanged with the model in Supplementary Table 4.

### Supplementary Table 4. Kinematic and dynamical fits to the diffraction data

Intensity at each measured spot was calculated twice: once assuming single electron scattering (Born) and once including multiple scattering (Bloch). Both calculations kept the same coordinates, geometry, scales and observations.

#### a Unmerged observations at the same coordinates

| Collection | Cutoff (Å) | Sweeps | All spots | Born $R_{all}$ | Bloch $R_{all}$ | Born $R_{obs}$ | Bloch $R_{obs}$ |
|---|---|---|---|---|---|---|---|
| Tyrosine, 5 × 5 | 0.70 | 25 | 75,742 | 0.4393 | 0.1979 | 0.3949 | 0.1323 |
| Tyrosine, 13 × 1 | 0.70 | 13 | 44,866 | 0.3275 | 0.1652 | 0.3119 | 0.1423 |
| Histidine salt | 0.61 | 37 | 141,807 | 0.3621 | 0.1863 | 0.3502 | 0.1635 |
| Treosulfan | 0.60 | 56 | 123,736 | 0.4352 | 0.2407 | 0.4155 | 0.2073 |

We divided the sum of absolute differences between observed and calculated amplitudes by the sum of observed amplitudes. We used $I > 3\sigma(I)$ for the observed subset and set observed amplitudes to zero for $I < 0.01\sigma(I)$.

As a check, we fitted one separate amplitude scale per sweep for each calculation so as to minimize $R_{all}$. Multiple scattering gave the lower $R_{all}$ in all 131 sweep comparisons.

#### b SHELXL fits to conventional and dynamically corrected intensities

| Collection | Conventional N / $R_{1,all}$ | Corrected N / $R_{1,all}$ | Corrected $R_{1,obs}$ | Corrected $wR_{2,all}$ | Corrected S |
|---|---|---|---|---|---|
| Tyrosine, 5 × 5 | 2,612 / 0.1620 | 2,298 / 0.0938 | 0.0864 | 0.2101 | 1.045 |
| Tyrosine, 13 × 1 | 2,662 / 0.1261 | 2,376 / 0.0777 | 0.0730 | 0.2016 | 1.044 |
| Histidine salt | 3,696 / 0.1923 | 3,077 / 0.0895 | 0.0793 | 0.2067 | 1.051 |
| Treosulfan | 2,604 / 0.2048 | 3,813 / 0.1388 | 0.1040 | 0.2904 | 1.082 |

N is the number of reflections in each refinement. The corrected fits kept Friedel mates separate and used only the working set. Conventional and corrected fits did not share the same reflection lists or weights. Panel a compares identical measurements. S is the SHELXL[14] goodness of fit.

#### c GROND refinement settings and selected models

| Collection | Preset | Cycles retained | Thickness (nm) | Parameters / restraints | NPD / split flags |
|---|---|---|---|---|---|
| Tyrosine, 5 × 5 | Standard | 5 | 500 (230–500) | 120 / 0 | 0 / 0 |
| Tyrosine, 13 × 1 | Standard | 4 | 380 (80–500) | 120 / 0 | 0 / 0 |
| Histidine salt | Fast | 1 | 210 (80–270) | 119 / 0 | 0 / 0 |
| Treosulfan | Fast | 1 | 250 (60–500) | 149 / 1 | 0 / 0 |

For each sweep we sampled the common geometry grid at 200 points per degree. Thickness is given as the median and range over the sweeps, and cycles count how many coordinate updates GROND kept. The fast preset allowed a single update. Parameter counts do not include sweep scales or thicknesses.

Of the 57 treosulfan sweeps, 56 contributed to panel a. One contributed only to completeness.

Both kinematic and dynamical refinements used atomic models. GROND[8] used reserved measurements to select the hand where applicable. We therefore report no independent free R factor.
